# Biomolecular condensates can modulate local ion channel activity

**DOI:** 10.64898/2026.12.06.766826

**Authors:** Anthony Gurunian, Keren Lasker, Ashok A. Deniz

## Abstract

Biomolecular condensates can often interact with cellular membranes to organize proteins and regulate biological processes. Although condensate-mediated clustering of ion channels has been observed, the direct consequences of condensates on channel function remain poorly understood. Here, we used single-channel electrophysiology to test whether condensates can locally modulate ion channel current. Using a classic model voltage-gated ion channel, alamethicin, we observed that condensates shift the conductance-voltage (G-V) curve and modulate kinetics and gating. Biomimetic polyallylamine/ATP condensates reduce the threshold for alamethicin activation, induce bursting kinetics, and substantially shift the all-points conductance histogram towards higher values. These effects are modulated by the polyallylamine-to-ATP concentration ratio and salt concentration, suggesting at least a partial electrostatic contribution. We also found that alamethicin partitions into the condensate-membrane interface, giving another partial mechanistic explanation to the shift in the G-V curve. Together, our work demonstrates that biomimetic condensates can directly modulate ion channel function and identifies electrostatic interactions and partitioning as potential mechanisms through which condensates influence membrane electrical activity, with substantial implications for cell biophysics and physiology.

## Introduction

Biomolecular condensates are intracellular viscoelastic droplets often composed of proteins, RNA, and other biomolecules alongside inorganic ions and water^[1-4]^. These condensates are often referred to as ‘membraneless organelles’ because they can compartmentalize biomolecules and cellular biochemistry without the use of a bounding lipid membrane. However, condensates can come into contact with and ‘wet’ cellular membranes in various biological contexts including T-cell activation^[5]^, autophagy^[6]^, and synaptic transmission^[7]^. In order to better understand the function of condensates in these and other processes, there has been great interest in studying condensate phase behavior, client partitioning, material properties, and more recently the electrical properties of condensates^[8-13]^. It was found that condensate formation in *E. coli* resulted in global changes in intracellular ion concentration and consequently membrane potential^[9]^. Previously, we showed that biomolecular condensates can induce local membrane potentials due to their electrical properties ^[12]^, and hypothesized that that this could result in modulation of ion channel activity, since many ion channels are voltage gated ^[14]^ and modulated by membrane electrical properties ^[15, 16]^. In addition to altering membrane voltage, condensates are able to alter local ion concentration^[13, 17]^ and pH^[18]^, induce changes in membrane curvature^[19, 20]^, and alter membrane lipid packing and hydration^[21]^. Since ion channels are sensitive to these physicochemical properties, we hypothesize that condensates should be able to modulate local ion channel activity via these or other mechanisms. Ion channels are implicated in numerous diseases related to muscle contraction, cardiac arrythmias, neuronal disorders, and others^[22]^, so understanding the mechanisms of ion channel regulation may contribute to future therapeutic strategies.

In order to modulate ion channel activity, we reason that the condensate must first meet several requirements. First, the condensate must wet or adsorb to the lipid bilayer. Second, the condensate likely must be laterally co-localized with the channel in the bilayer plane, which could occur stochastically but could also be enhanced by some kind of binding interaction. Due to the multivalent nature of condensates, such binding implies that the ion channels will laterally de-mix and partition into the condensate-associated membrane region. Indeed, several papers have shown ion channel clustering at the condensate-membrane interface^[23-25]^. Furthermore, one paper^[7]^ looked at the effect of 1,6-hexanediol (which globally dissolves condensates, but may have other effects^[26, 27]^) on downstream neurotransmission, but not on the level of ion channels. Another paper^[28]^ showed that mutations in an auxiliary subunit of AMPA receptors that impair its phase separation with PSD-95, significantly attenuate AMPA receptor mediated excitatory post-synaptic currents (EPSCs) likely due to impaired synaptic localization. However, no one has shown the direct functional consequence of ion channel-condensate interaction on ion channel activity. Here, we show that biomolecular condensates can directly modulate the activity of alamethicin, a classical model voltage-gated ion channel.

## Results

### Condensates can alter ion channel activity

To determine whether condensates can directly modulate ion channel activity with mechanistic understanding, we built a homemade single-channel electrophysiology workstation inspired by the OpenPicoAmp ^[29, 30]^. The setup consists of headstage and amplifier circuitry on a single PCB which connects to a planar lipid bilayer chamber with cis and trans compartments separated by a Teflon film with a 150-200 μm aperture (**Figure 1A**). This allows us to measure pico-ampere (pA) currents from single ion-channels with millisecond (ms) time resolution. We used a model system consisting of the voltage-gated channel alamethicin, and polyallylamine hydrochloride (PAH) – adenosine triphosphate (ATP) complex coacervates. PAH is a synthetic polyamine with similar features to polylysine and lysine-rich regions important in condensate forming proteins ^[31-33]^, and ATP is a ubiquitous biomolecule in the cell which has been shown to modulate condensate properties ^[34, 35]^. To avoid hysteresis associated with alamethicin, we used a voltage step protocol which alternates between 0 V and increasingly positive voltages (see **SI methods)**, and we also optimized the voltage range per condition (note different voltages in **Figure 1B**) to avoid membrane rupture. Using this system, after a buffer only (control) recording, we sequentially did recordings with addition of PAH, and increasing concentrations of ATP to the cis compartment. With buffer only, we observe the characteristic ladder-like stochastic gating pattern of alamethicin channel current (**Figure 1B** left and zoom), consistent with previous work^[36]^.

**Figure 1.**
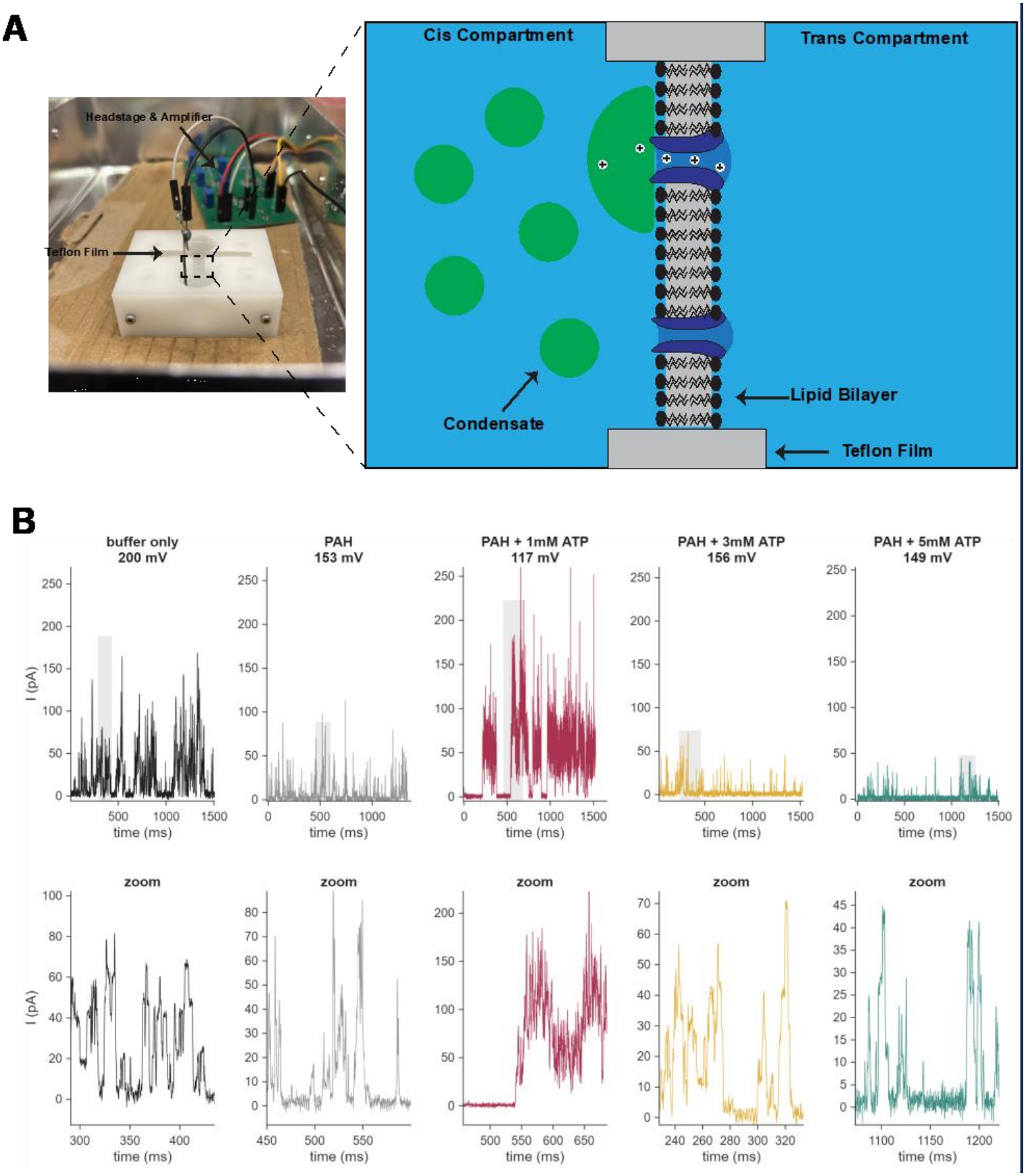
(A) Planar lipid bilayer electrophysiology workstation (B) Representative current recordings of alamethicin in DPhPC bilayers with buffer only (100 mM KCl, 10 mM HEPES pH 7), and with sequential addition of 60 μM PAH, 1 mM ATP, 3 mM ATP, and 5 mM ATP. Note different voltages indicated next to each condition.

Upon addition of the first 1 mM ATP, we visually observed an increase in turbidity in the chamber indicating the formation of biomolecular condensates. From the current traces (Figure 1B middle) we immediately observed qualitative differences in alamethicin gating. First, with addition of PAH/ATP condensates, comparable levels of alamethicin activity could be observed at much lower voltages vs the buffer-only control. Furthermore, in contrast with the ladder-like stochastic gating pattern in buffer only, addition of PAH/ATP condensates seemingly induced *bursts* of current in larger conducting units, separated by silent periods of no channel activity (**Figure 1B middle**). These effects were mostly reversed as ATP concentration was increased to 3 mM and 5 mM, even though the solution still remained turbid, indicating that the concentration ratio of the coacervating components is also important **(Phase Diagram in Figure S1)**. In addition, condensates only without alamethicin showed only baseline current traces (**Figure S2)**.

### Condensates induce substantial changes in thermodynamic and kinetic properties of alamethicin

Next, to get a better understanding of the results, we analyzed the current recordings quantitatively. Alamethicin conductance has an exponential dependence on applied voltage, and a power law dependence on the peptide concentration which can be described by the equation

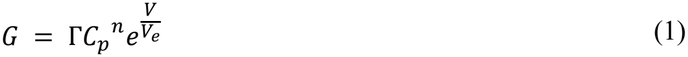

where G is the conductance, Γ is a constant, *C*_*p*_ is the alamethicin (peptide) concentration, *V* is the applied voltage, and *V*_e_ is a constant ^[37]^. We took the logarithm of the average conductance at different applied voltages (ln *G* = *aV* + *b*) and fit a straight line to the data (**Figure 2A**). Since each membrane may have slightly different alamethicin concentrations, the power law dependence on the concentration can create a significant variability in the raw data of a single experimental condition, so it is better to do same-membrane paired comparisons on changes in activity and gating. The activation voltage shift (ΔV) is the horizontal translation of a condition’s G-V data that best superimposes onto the fitted buffer-only control curve. PAH by itself was able to produce a -52.4 ± 4.9 mV shift in the voltage of alamethicin activation; formation of condensates (60 μM PAH, 1 mM ATP) induced a -92.4 ± 4.3 mV shift, but increasing ATP to 3 mM reduced the magnitude of the shift to -34.3 ± 3.1 mV **(Figure 2B)**.

**Figure 2.**
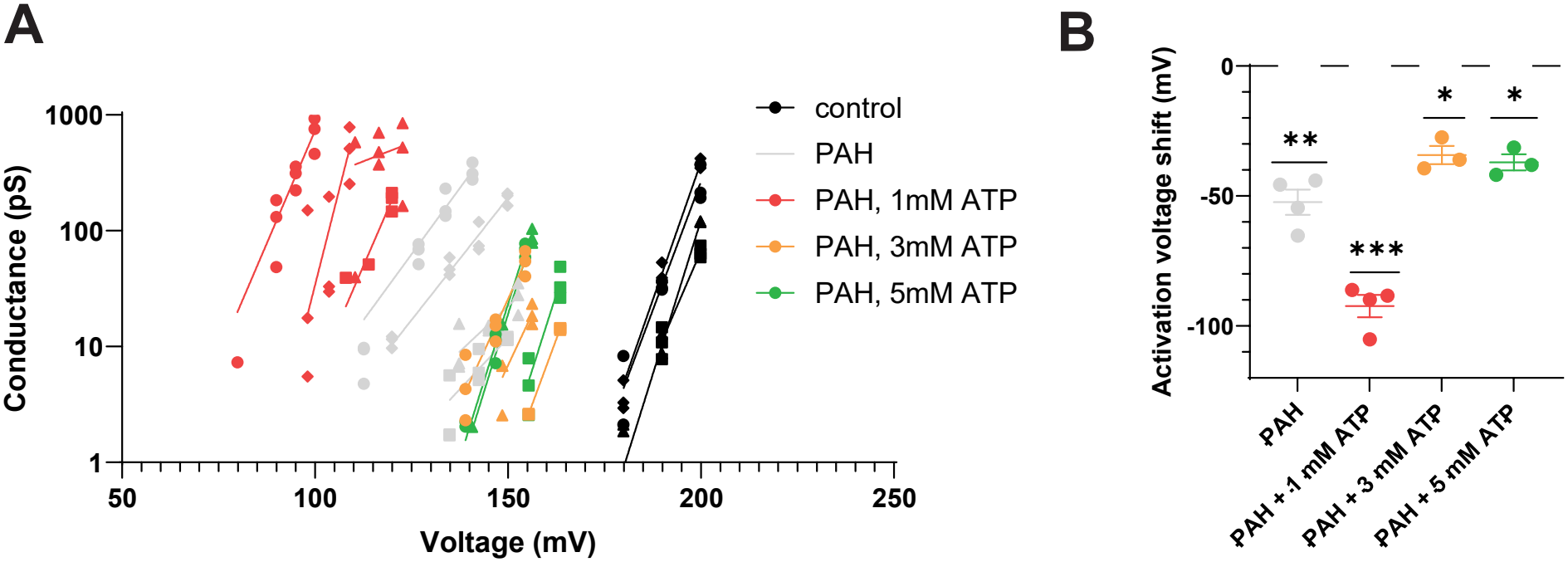
(A) Conductance vs. voltage fits of alamethicin data (*Circles* – membrane 1, *squares* – membrane 2, *diamonds* – membrane 3, *triangles* – membrane 4). (B) Activation voltage shift in reference to buffer only control (100 mM KCl, 10 mM HEPES pH 7). PAH concentration is 60 μM. Statistical analysis is one-sample t-tests of within-membrane differences against zero, with Holm–Šídák correction across conditions (p < 0.001,*** |p < 0.01,** | p < 0.05*).

Next, many quantities of interest related to kinetics, as well as conductance histograms, will depend on the level of alamethicin activation. Since different experimental conditions have shifted conductance-voltage curves (**Figure 2)**, the correct thing to do is to compare different conditions at similar levels of activation rather than voltage. To estimate the activation at a given voltage-step we decided to use ‘duty-cycle’ where, for example, a duty-cycle of 0.5 means the current is above background level 50% of the time. We analyzed segments with a duty cycle closest to 0.4 (40% active), as a convenient reference point for comparison (See **Figure S4**). From the all-points conductance histogram (**Figure 3A**) we see that most conditions have a pattern of evenly spaced peaks corresponding to multiples of a unit conductance (around 100 pS). However, for the 60 μM PAH + 1 mM ATP (condensate) condition, there is mainly a broad peak at much higher conductance (with still a substantial baseline peak), potentially reflecting channel gating in larger conducting units. To estimate the size of effective conducting units, we calculated the apparent single-channel conductance, 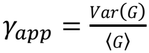, from fluctuation analysis^[38, 39]^. Since *G* = γ*N*, where N is the number of open pores and γ is the unit conductance from the spacings in the conductance histogram **(Figure 3A)**, 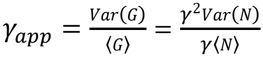. If channel gating reflects an ideal Poisson process, *Var*(*N*) = ⟨*N*⟩ and *γ*_*app*_ = *γ*. If *Var*(*N*) = *k*⟨*N*⟩, with *k* > 1, then *γ*_*app*_ = *kγ* consistent with larger effective conducting units, or bursting kinetics. The buffer-only control condition already has some amount of bursting (*γ*_*app*_ > 100 *pS*) which is expected for alamethicin^[36, 40]^, but interestingly, the PAH only condition has a significantly lower *γ*_*app*_, reflecting smaller conducting units or more independent gating (**Figure 3B**). We see that for the 60 μM PAH + 1 mM ATP (condensate) condition, *γ*_*app*_ is significantly elevated compared to the control, reflecting larger conducting units or increased bursting activity. Next, we calculated a crude measure of the kinetics, the median open-event lifetime, where an open-event is defined as a continuous segment where the current stayed above background (which would correspond to one or more channels being open). We see that the 60 μM PAH + 1 mM ATP (condensate) condition has significantly elevated open-event lifetimes (**Figure 3C**,**D**). Finally, to look at a more unbiased measure of the channel kinetics, we measured the autocorrelation function and found significantly longer correlation times for the 60 μM PAH + 1 mM ATP (condensate) condition (**Figure 3E**,**F**). Altogether, the data suggest that biomolecular condensates reduce the voltage of channel activation and induce correlated gating or bursting of channels in larger conducting units.

**Figure 3.**
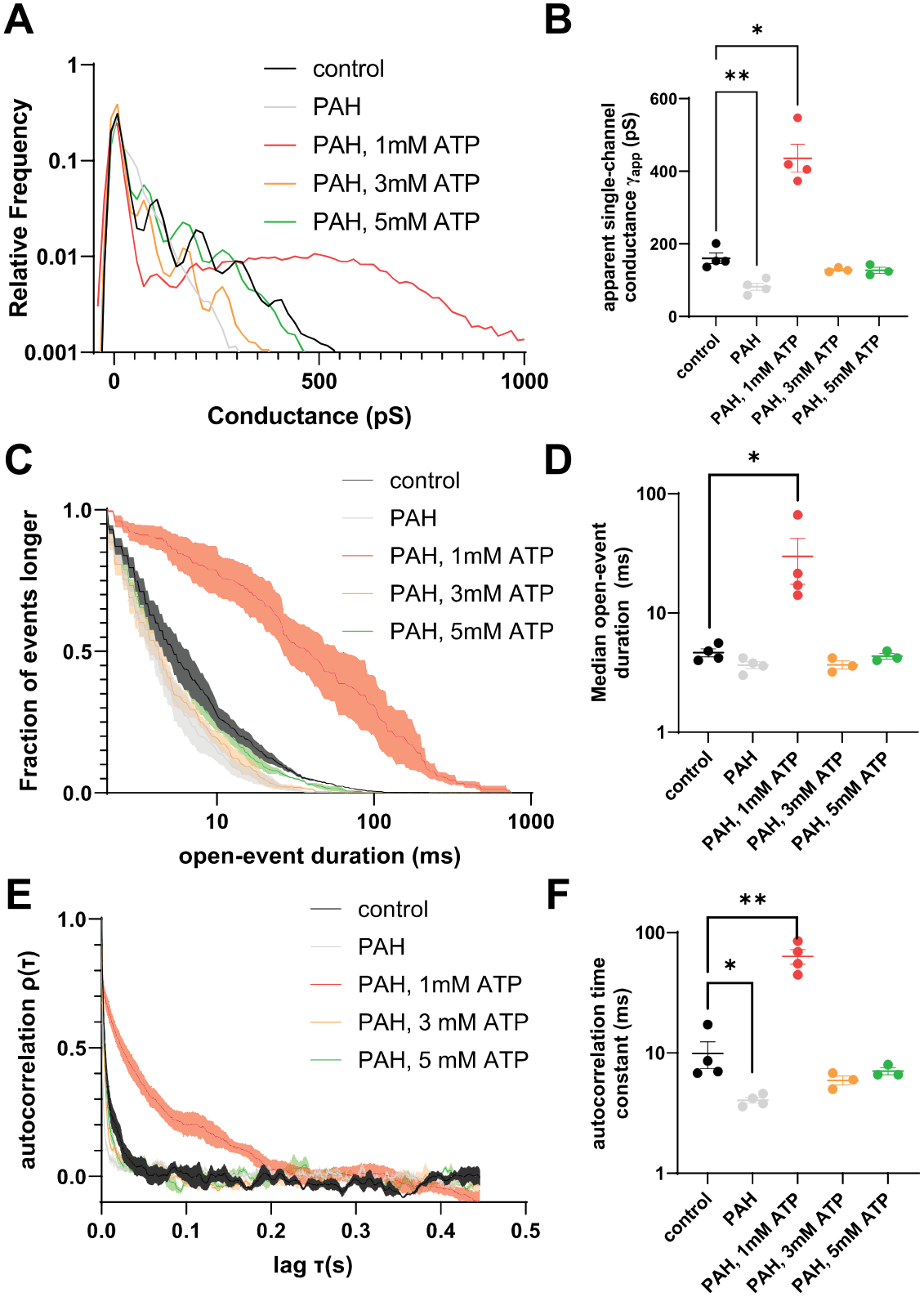
(A) All-points conductance histograms of leak subtracted conductance (B) apparent single-channel conductance: 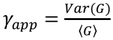; statistical analysis is mixed-effects model with Geisser–Greenhouse correction and Dunnett’s multiple comparisons against buffer only control (C) Distribution of open-event durations (D) Median open-event duration; statistical analysis is mixed-effects model with Geisser–Greenhouse correction and Dunnett’s multiple comparisons against buffer only control on the log-transformed data (E) Current autocorrelation function (F) Autocorrelation time constant (lag at which ρ falls to 1/e of its amplitude at 1 ms); statistical analysis is mixed-effects model with Geisser–Greenhouse correction and Dunnett’s multiple comparisons against buffer only control on the log-transformed data. All panels compare conditions at the steps nearest 40% duty cycle. Mean duty cycle across membranes: (buffer only: 0.44, PAH: 0.39, PAH, 1mM ATP: 0.41, PAH, 3mM ATP: 0.22, PAH, 5mM ATP: 0.45). (p < 0.01,** | p < 0.05*)

### Probing the mechanism of the observed changes

To understand the mechanism of the condensate-induced shift in activation voltage, we revisited Equation 1. A simple calculation shows that partitioning of alamethicin in the condensate-wetted membrane region with partition coefficient K (increasing the local concentration to KC_p_) would result in a voltage shift of Δ*V* = −*V*_e_*n* ln *K* in the G-V curve. We labeled an alamethicin analogue (with a free N-terminal amine, C-terminal carboxyl, and Aib residues replaced by Leu ^[41]^) with Atto655 NHS ester, to visualize its localization in Giant Unilamellar Vesicles (GUVs) wetted by PAH/ATP condensates. We found that the alamethicin analogue partitions into the condensate-wetted membrane region for the PAH + 1 mM ATP condition (K = 3.53 ± 0.40), but not for the PAH + 3 mM ATP condition (K = 1.22 ± 0.26) **(Figure 4 A,B)**. Using the equation Δ*V* = −*V*_e_*n* ln *K* with *V*_e_ = 4.9 (from the slope of our buffer only G-V curve fits), and n = 9^[42, 43]^, we estimated that, for the PAH + 1 mM ATP condition, the partition coefficient results in a Δ*V* of -51.9 ± 5.1 mV **(Figure 4C)**. Note that this represents only a partial contribution to the observed ΔV of -92.4 ± 4.3 mV at the 1 mM condition **(Figure 2B)**. Hence, next, we asked whether there could be an electrostatic component to Δ*V* by looking at the effect of changing the salt concentration, which should screen charge interactions. We found that Δ*V* was significantly attenuated with increasing salt concentration for the PAH + 1 mM ATP (condensate) condition but not the 3 mM ATP and 5 mM ATP conditions **(Figure 4D**; also see phase diagram in **SI Figure S1** – notably there is increased turbidity at 1 mM ATM at the higher salt concentration), suggesting there could be an electrostatic component as well. Therefore, we suggest that the -92.4 mV shift for the PAH + 1 mM ATP condition **(Figure 2B)** may be due to a combination of partitioning and electrostatic effects.

**Figure 4.**
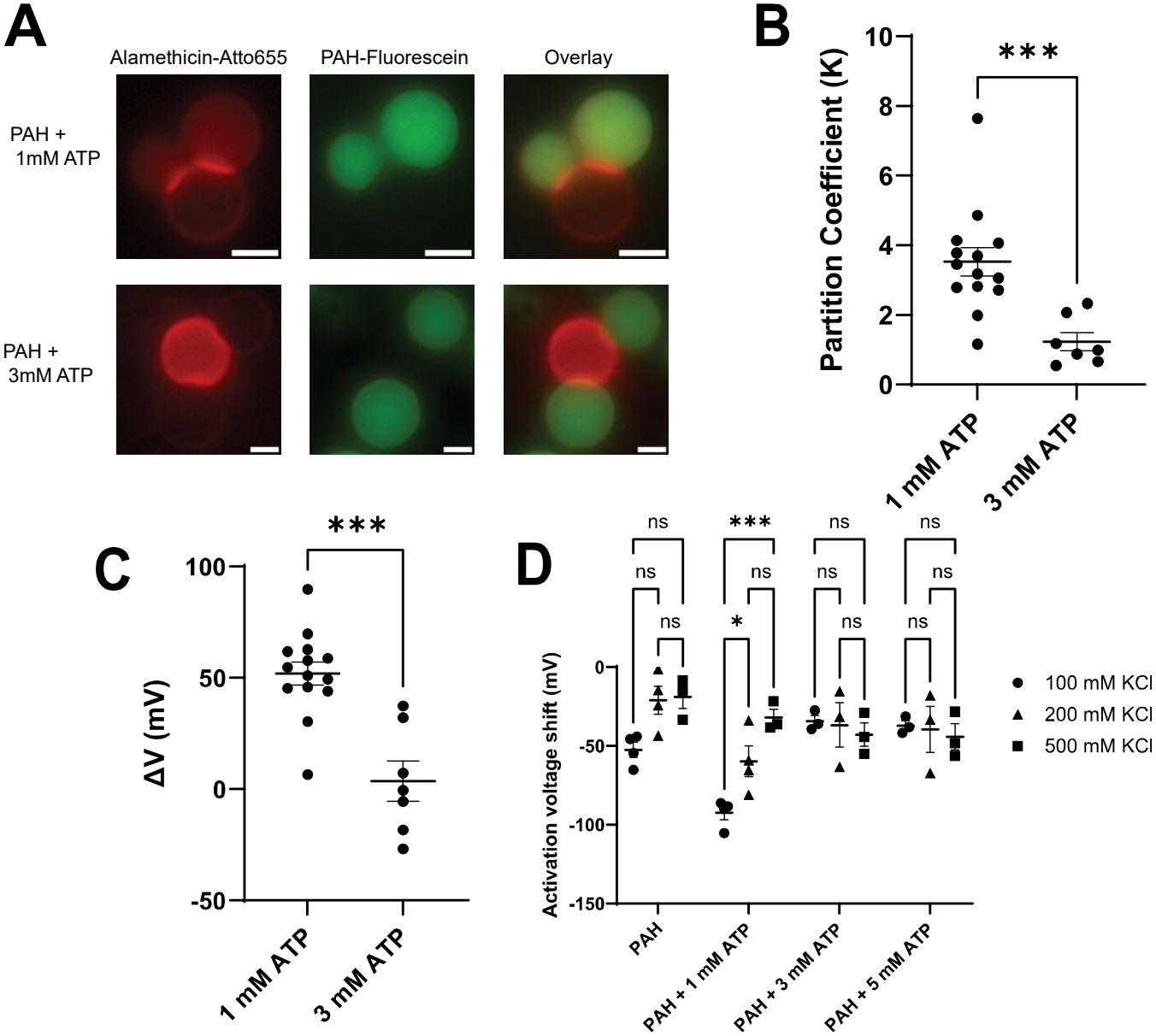
(A) Fluorescence imaging of an alamethicin analogue labeled with Atto655 in GUVs with wetted PAH/ATP condensates (10 nM alamethicin-atto655; condensates formed with 60 μM PAH, x mM ATP, 125 nM PAH-Fluorescein) (B) Measured partition coefficient 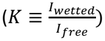 from microscopy images; Statistical analysis is t-test with Welch’s correction (p < 0.001*). (C) Partition coefficient transformed to ΔV using Δ*V* = −*V*_e_ *n* ln *K*; Statistical analysis is t-test with Welch’s correction (p < 0.01*). (D) Salt effect on activation voltage shift in reference to buffer only. Statistical analysis is Two-way mixed-effects model with additive condition (within-membrane) and salt (between-membrane) as factors and membrane as a random effect; interaction p < 0.0001. Simple effects comparing salt conditions within each additive condition by Šídák’s multiple comparisons. p < 0.05,*| p < 0.001,***)

## Discussion

We have shown for the first time that biomolecular condensates can directly modulate ion channel activity. Studies of ion channels using planar lipid bilayer electrophysiology often use simple solutions of buffer and salt in the cis and trans compartments. While this is good for studying the electrophysiological properties of single ion channels, it is a poor model for the more complex and crowded intracellular environment and can miss rich physiological behaviors present in real cells. One important such constituent is biomolecular condensates which are ubiquitously found in cellular environments. Here, we showed that the classic voltage-gated channel alamethicin can be modulated by PAH/ATP condensates using planar lipid bilayer electrophysiology. We found that the condensates shift the G-V curve, alter the conductance histogram, and modulate the kinetics and gating of alamethicin.

These effects were dependent on the PAH-to-ATP ratio and salt concentration, indicating that the channel activity is connected to the thermodynamic state of the condensates. We connected some of our electrophysiological findings to the observation that the condensates can partition alamethicin channels and cluster them on the wetted membrane, leading to a shift in the G-V curve via the equation Δ*V* = −*V*_e_*n* ln *K* **(Figure 4A-C)**. We should note that this equation is only valid if the thermodynamically favorable interaction between the condensate and alamethicin is maintained during the insertion and assembly steps of channel formation. For example, if the binding interaction is lost during insertion, this is equivalent to increasing the insertion free energy, leading to decreased channel formation. Analogously, for enzymatic reactions in condensates, the interactions which drive the partitioning and increase of local reactant concentration often decrease their mobility in the condensate, resulting in competing effects on the reaction rate^[44]^.

While we concluded that the observed activation voltage shift is due to a combination of partitioning and electrostatic effects, the altered conductance histogram and kinetic effects are still unexplained. One paper found that lipids with high spontaneous negative curvature (such as DOPE), shift the alamethicin conductance distribution to higher conductance states and increased the duration of bursts ^[40]^. From our microscopy images, we see that wetting of the membrane by PAH/ATP condensates induces a change in curvature, in support of the possibility that these effects are related to changes in membrane curvature. Another paper found that alamethicin exhibits mechanosensitive channel activity due to the relationship between pore area and membrane tension^[45]^. They derive the equation

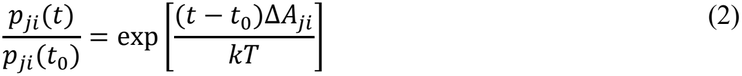

where *p*_*ji*_ (*t*) is the relative probability for the channel to be in conductance state j over state i at membrane tension t, and Δ*A*_*ji*_ is the membrane area change between the two states. From the Neumann’s triangle equations^[46]^, we can write down the equation

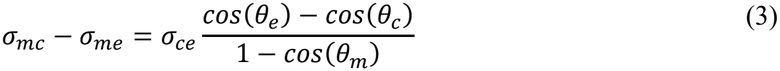

where subscript m denotes the membrane, subscript c denotes the condensate, and subscript e denotes the external solution. Since *σ*_*mc*_ − *σ*_*m*e_ is the tension difference between the wetted membrane and free membrane, it can be substituted for (*t* − *t*_0_) in equation 2 yielding

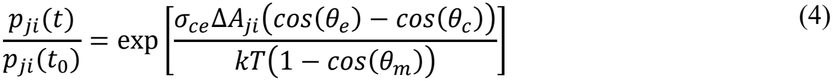

Using reasonable values of *σ*_*c*e_ = 0.5 *mN* *m*^−1^, Δ*A*_*ji*_ = 120 Å^2 [45]^, *kT* = 4.1 × 10^−21^*J, θ*_e_ = 60°, *θ*_*c*_ = 150°, *θ*_*m*_ = 150°, this gives 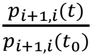 of 1.11 or an 11% increase in probability in state i+1 over state i. Over 5 conductance steps (state i to state i+5), this becomes 1.11^5^ = 1.68 or a 68% increase in probability in state i+5 or state i, potentially contributing to our observed shift in the conductance histograms **(Figure 3A)**.

A necessary consequence of our result is that the membrane current will also be localized in the vicinity of the condensate (it may also be possible that membrane mediated effects could be propagated towards distal regions). In the cell, local activation of ion channels may contribute to spatiotemporal regulation of cell signaling. Since ions like Ca^2+^ can easily diffuse and have many different intracellular effects, it may be beneficial to generate localized ion fluxes to prevent off-target effects^[47, 48]^. One example is the RIM/RIM-BP condensate at the neuronal pre-synapse which coordinates calcium flux with the release of synaptic vesicles containing neurotransmitter^[24, 25]^. In addition, since condensate phase behavior and material/other physical properties are responsive to the thermodynamic state of the cell, condensates may act as transducers of various biophysical factors (e.g., pH, temperature) to channel activity. Conversely, ionic flux through a condensate-activated ion channel may, by locally raising ion concentration, result in condensate dissolution, de-wetting, or a change in condensate properties, leading to a negative feedback mechanism. Finally, based on our previous work on charged condensates^[8]^, we had suggested^[49]^ (and others provided support for cellular ^[50]^) feedback regulatory loops arising from reentrant behavior in condensates. Therefore, these different feedback mechanisms have the potential to couple to and provide complex regulatory control over related cellular processes.

In summary, we have shown here that condensates can directly alter ion channel function. Our data are consistent with a combination of condensate induced channel clustering and electrostatic mechanistic contributions to the observed effects. The observations and conceptual advance reported here now open the door to future work that can further explore the biophysical effects of condensates on the function of this and other ion channels. Our work also has high potential implications for biology, including in the context of synaptic/neuronal/T-cell biology, via potential effects such as localized ion fluxes, feedback loops, transduction of local cellular conditions, and coupling with additional features such as membrane curvature and time-dependent condensate material or other properties.

## Materials and Methods

Detailed experimental methods for sample preparation, planar lipid bilayer electrophysiology, imaging and analysis, sample labeling and materials are provided in the Supporting Information.

## Artificial Intelligence Use Statement

Claude AI (Anthropic) was used to generate analysis code for this work. The AI generated analysis code was checked for functionality and validity by independently generating simulated data and running it through the analysis code. The output metrics were compared to analytical estimates derived from the parameters used to create the simulated data. See SI for more information.

## Acknowledgements

A.D. gratefully acknowledges support from the NIH/NIGMS (grant R35GM130375). K.L. acknowledges support from the NIH (grant R35GM165767). A.G. gratefully acknowledges support from the Professor Ian A. Wilson Endowed Fellowship for structural biology in the Skaggs Graduate School of Chemical and Biological Sciences (at Scripps Research), and an ARCS Foundation San Diego Chapter Scholarship. The authors also thank various lab members of the Deniz, Lasker and Racki Labs for their thoughtful contributions and discussion.

