## Supplementary Material for "Biomolecular condensates can modulate local ion channel activity"

#### SUPPORTING INFORMATION

(Supplementary Figures & Materials and Methods)


Anthony Gurunian, Keren Lasker & Ashok A. Deniz

Department of Integrative Structural and Computational Biology, The Scripps Research Institute, 10550 N. Torrey Pines Rd., La Jolla, CA 92037

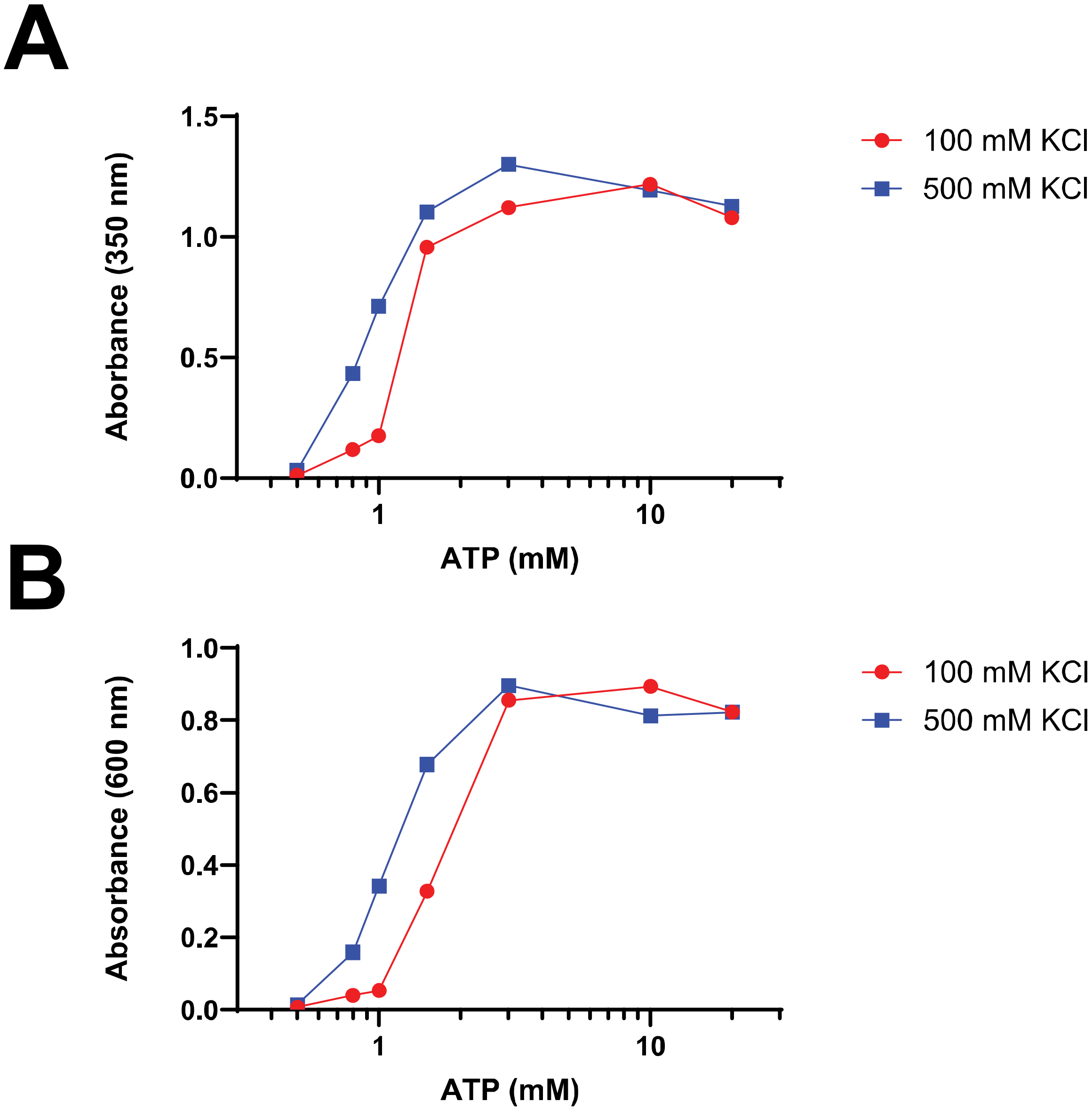


**Figure S1:** Turbidity phase diagrams of PAH/ATP condensates at varied salt concentrations. All conditions contain 60 µM PAH (15 kDa), and 10 mM HEPES (pH 7). **(A)** Absorbance at 350 nm **(B)** Absorbance at 600 nm

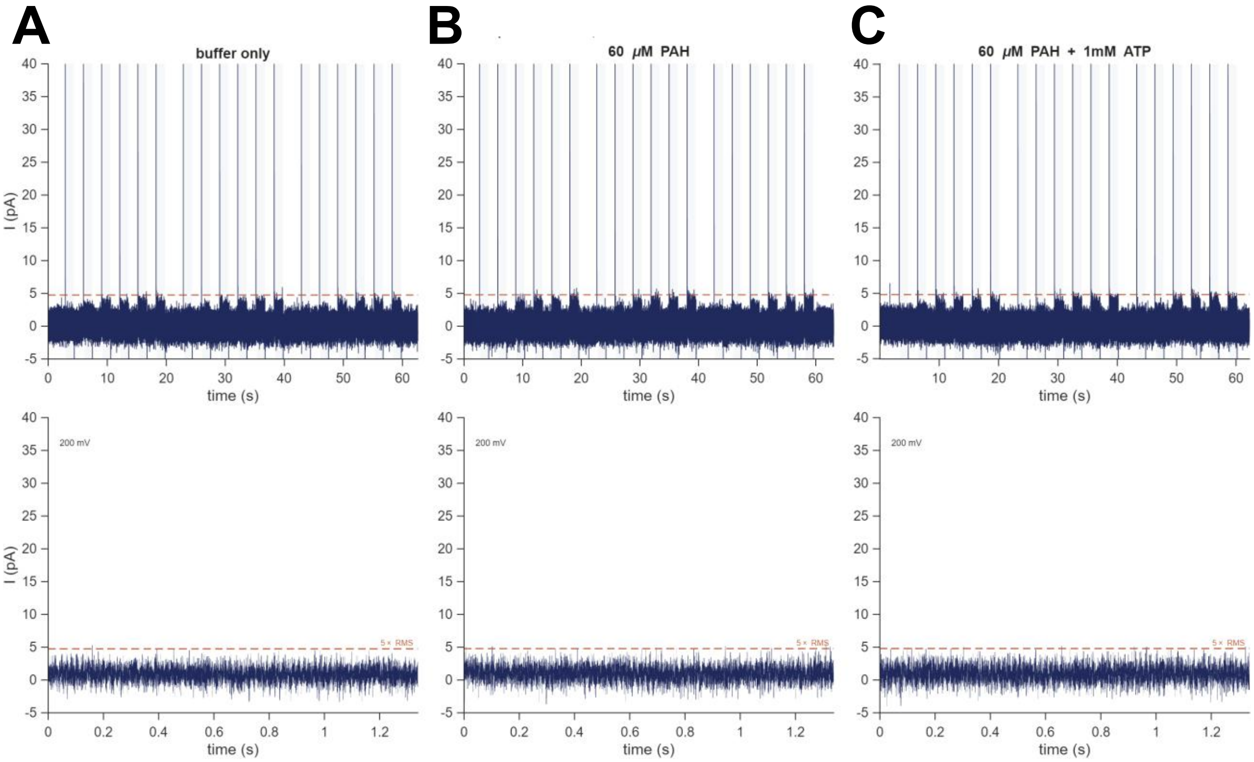


**Figure S2:** Control experiment without alamethicin indicates that condensates alone do not produce membrane current. Same voltage protocol as in main-text was applied to DPhPC planar lipid bilayers. **(A)** Buffer only (100 mM KCl, 10 mM HEPES pH 7). **(B)** 60 μM PAH. **(C)** 60 μM PAH + 1 mM ATP. Bottom row shows zoomed in traces from highest voltage step (200 mV).

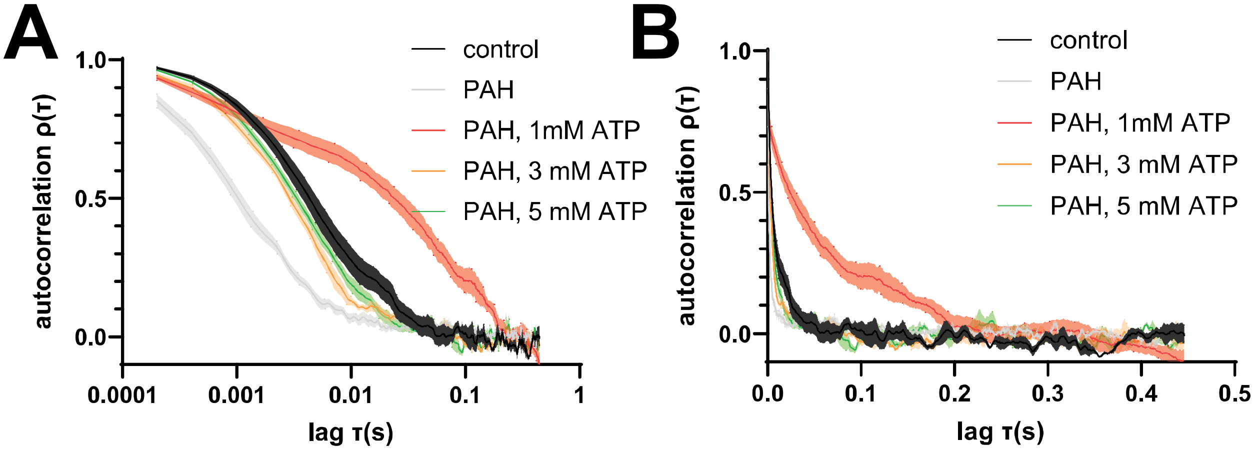


**Figure S3:** Current autocorrelation function reproduced from Figure 3E **(A)** x-axis on log scale **(B)** x-axis on linear scale

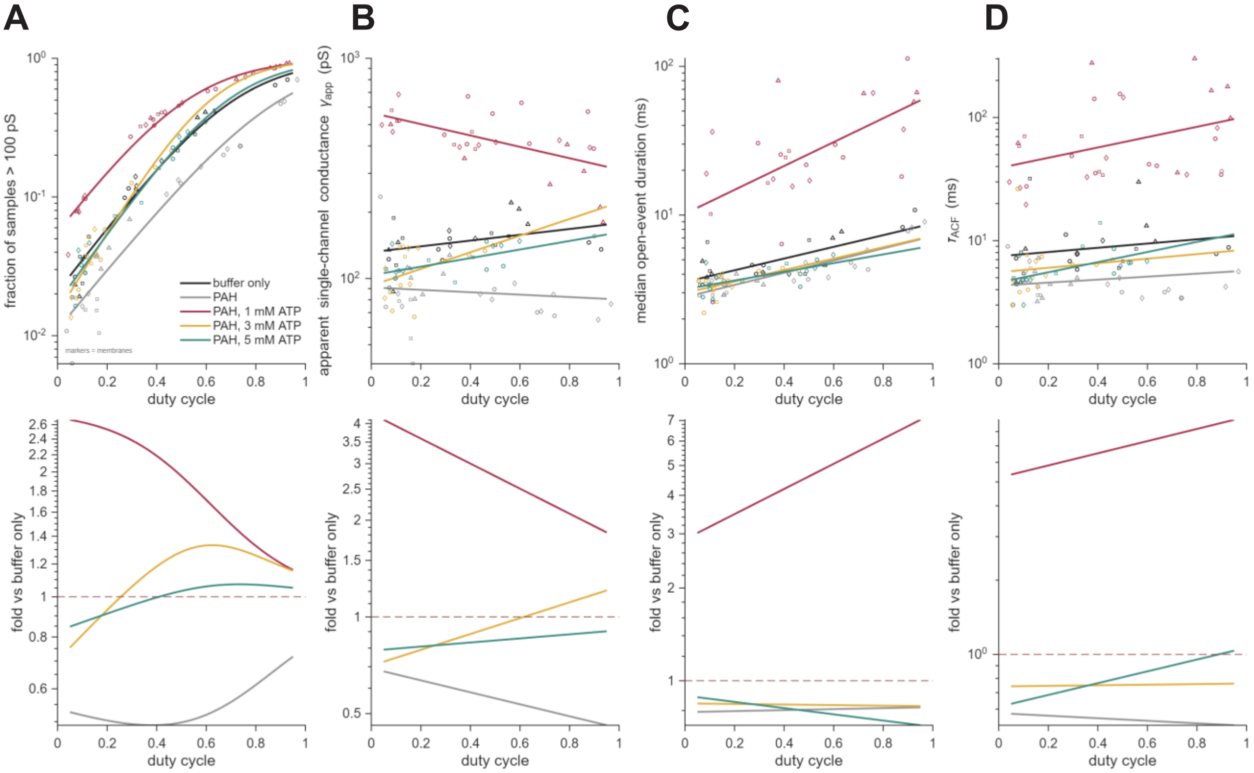


**Figure S4:** Metrics vs. duty cycle. **(A)** fraction of samples > 100 pS **(B)** Apparent single-channel conductance $\gamma_{app} = \frac{1}{V}\frac{Var(I)-\sigma_{bg}^2}{(\langle I\rangle - G_{leak}V)}$ **(C)** Median open-event duration **(D)** Autocorrelation time constant. Main-text used duty-cycle of 0.4 as point of comparison. For panel (A) each condition was separately fit using a logistic equation $y = \frac{1}{1+e^{-(a+bx)}}$; for panels (B-D) each condition was separately fit using an exponential equation $y = e^{(a+bx)}$. (Top) per-condition fits of pooled data across membranes. (Bottom) per conditions fits as a fold-change referenced to buffer only control. As can be observed, the major trends we note in the main text hold for much of the range of duty cycle. Not surprisingly, the fraction of samples above threshold converges towards 1 at high duty cycle.

### Materials and Methods:

#### *Materials:*

1-palmitoyl-2-oleoyl-sn-glycero-3-phosphocholine (POPC) was purchased from Avanti Polar Lipids (Alabaster, AL). Mineral Oil (USP grade) was purchased from Target (Up & Up). 1,2-diphytanoyl-sn-glycero-3-phosphocholine (DPhPC), Polyallylamine hydrochloride (PAH), and n-Dodecyl-β-D-maltoside (DDM) was purchased from AmBeed (Buffalo Grove, IL). ATP disodium salt hydrate (587.17 Da) was purchased from MedChemExpress (Monmouth Junction, NJ). ATTO 655 NHS-ester was purchased from ATTO-TEC (Siegen, Germany). Alamethicin was purchased from Cayman Chemical (Ann Arbor, Michigan). Our alamethicin analogue (sequence: LPLALAQLVLGLLPVLLEQF) was custom ordered form ABclonal (Woburn, Massachusetts).

#### *Home-made planar lipid bilayer electrophysiology workstation*

A PCB with the headstage, amplifier, and analog filter circuitry[1, 2] was drawn in KiCad, and ordered from JLCPCB (Shenzhen, China). PCB schematic is included in supplementary material. The circuit consists of a Transimpedance amplifier stage which uses a 1 GOhm feedback resistor, a capacitance compensation stage to cancel the pole created by the parasitic capacitance of the 1 GigaOhm resistor, an amplification and offset stage, and an analog filter stage. The output of the circuit is connected to an AD3 Analog to Digital Converter from Digilent (Austin, TX) which also serves as the function generator. The AD3 is connected to a laptop where data is recorded using the WaveForms software. Upon first use, the circuit should be connected to a test capacitor with a known capacitance, and the potentiometers in the capacitance compensation stage should be adjusted to achieve a maximally flat square wave in response to an applied triangle wave. Also, the offset and gain potentiometers should be adjusted to the desired range, and the recorded output from the AD3 (in mV) should be compared to the expected theoretical current from the capacitor ($I = C*dV/dt$) to determine the appropriate conversion factor. We set the gain so that 1mV = 1pA. Silver chloride electrodes were soldered to the male end of Dupont wires which were connected to the PCB. Planar lipid bilayer chamber was machined from Delrin by JLCCNC (Shenzhen, China). The chamber and PCB were enclosed in an aluminum lunch box (Faraday Cage), and wires (power, ground, waveform generator, output signal) connecting from the AD3 to the PCB were fed through a small hole drilled in the wall of the box. Crucially, an additional Dupont wire was connected from the PCB ground node to the wall of the aluminum box by using a screw to ground the faraday cage. Note that there is a voltage divider circuit on the PCB between the output of the AD3 function generator and the ‘voltage command’ electrode connecting to the planar lipid bilayer chamber, so the actual voltage delivered to the chamber is $1/11^{th}$ of the voltage generated by the AD3 function generator. This is to reduce noise which results from the digital nature of the function generator.

A 100 µm thick Teflon film separated the two compartments of the chamber which was sealed with silicone grease to prevent leakage. A 150-200 µm circular aperture was made in the film by first making an indentation in the center of the film (without making a hole) using a 0.2 mm diameter blunt needle and then shaving off the convex surface with a stainless steel razor and briefly passing a strand of hair through the aperture to polish. Using this approach, the shaved side of the aperture will have a slight volcano-like convex shape and the opposite side will have a concave shape. In this paper we always use the concave side as the cis (voltage-command) compartment, and the shaved side is the trans (ground) compartment.

##### *Planar lipid bilayer electrophysiology with biomolecular condensates*

To start the experiment, the chamber was filled with buffer (1.7 mL in each compartment). Then the aperture was pre-treated/conditioned by adding lipids (10 mg/mL DPhPC in n-decane) to the aperture on one side of the film with a 10 µL pipette tip and allowed to incubate for 20-30 minutes. This was repeated for the opposite side of the aperture. At this point the aperture contains a thick lipid plug, so we pipette up and down with a 1000 µL pipette several times (the buffer level goes above and below the aperture height when pipetting) to thin into a lipid bilayer. We apply a 110 mV, 100 Hz triangle wave throughout to monitor bilayer capacitance which is typically around 75 – 100 pF in our experiments. We let the membrane ‘age’ for 10 minutes before starting an experiment. We then add 0.85 µL of a 0.05 mg/mL alamethicin ethanol stock to each side of the chamber, resulting in a final concentration of 25 ng/mL alamethicin and 0.05% ethanol. After gentle stirring for 30 seconds with a magnetic stir-bar, we allow the system to incubate while checking for channel activity. We wait 20-30 minutes during the slow process of channel incorporation into the membrane. When ready, we start with the buffer only (control) recording. To avoid hysteresis associated with alamethicin, we use a voltage step protocol which alternates between 0 V and increasingly positive voltages following the (normalized) series: [0, 0.2, 0, 0.5, 0, 0.8, 0, 0.9, 0, 0.95, 0, 1, 0]. This sequence has a period of 20s and is repeated three times per condition, giving recording lengths of about 60s. Next, we added 34 µL PAH from a 3 mM (45 mg/mL) stock to a final concentration of 60 µM while stirring for 20-30 seconds, and then did another recording. Between recordings we did a quick test to determine the optimal voltage range for a given condition (too low would lead to no current, too high could lead to membrane rupture). Next, we added 17 µL ATP from a 100 mM ATP (disodium salt, pH 7) stock to a final concentration of 1 mM while stirring for 20-30 seconds and observed an increase in turbidity indicate condensate formation. After doing another recording, this was repeated for 3 mM ATP and 5 mM ATP conditions completing a single experimental set.

##### *Preparation of Giant Unilamellar Vesicles* (GUVs)

The Inverted emulsion method was used to generate Giant Unilamellar Vesicles (GUVs)[3, 4]. Briefly, lipids from stock solutions in chloroform (10 mg/mL) were dissolved in mineral oil for a final concentration of 0.6 mg/mL and heated at 80°C in a fume hood to evaporate the chloroform. First, 250 µL outer aqueous solution (50 mM Tris-HCl (pH 7.5), 500 mM Glucose) was added to a 1.5 mL microcentrifuge tube. In a separate 2 mL microcentrifuge tube, 20 µL inner aqueous solution (50 mM Tris-HCl (pH 7.5), 500 mM Sucrose) was combined with 400 µL of lipids in oil (0.15 mg/mL lipid) and vortexed on high for 40-60 seconds to create an emulsion. The emulsion was then gently pipetted on top of the bottom aqueous solution and incubated at room temperature for 20 minutes to equilibrate the oil-water interface. The tube was then centrifuged at 10000 g for 10 minutes, producing a pellet of vesicles. The oil layer and part of the aqueous layer was pipetted off, and the pellet was resuspended in 100 µL of bottom aqueous solution. The 100 µL vesicle suspension was then combined with 400 µL of bottom aqueous solution in a new 1.5 mL microcentrifuge tube and centrifuged at 5000 g for 5 minutes. The buffer was then exchanged with the experimental buffer (380 mM glucose, 100 mM KCl, 10 mM HEPES pH 7) to match the ionic conditions of the electrophysiology experiments while remaining isosmotic but maintaining the density gradient with the inner solution.

##### *Fluorescent labeling*

PAH-fluorescein:

We followed a labeling protocol from Thermo Scientific for NHS-Fluorescein (https://assets.thermofisher.com/TFSAssets/LSG/manuals/MAN0011647_NHSFluorescein_UG.pdf). Briefly, we incubated polyallylamine with NHS-Fluorescein at a 1:1 molar ratio for 1 hour in the dark at room temperature in a 20 mM HEPES (pH 8.2) buffer. We then removed excess dye by passing the sample through a Pierce™ Dye Removal Column (ThermoFisher catalog no. A44296).

Alamethicin-Atto655:

We combined 2 µL of our Alamethicin analogue (10 mg/mL stock in methanol), 8 µL of Atto655 NHS ester (1.1 mM stock in DMSO), and 1 µL triethylamine (100 mM stock in DMSO) for a final concentration of 0.84 mM alamethicin, 0.8 mM Atto655 NHS ester, and 9 mM triethylamine, and incubated for 2 hours at room temperature, then diluted tenfold into EB buffer (10 mM HEPES pH 7, 25 mM NaCl, 2 mM DDM), and quenched for 10 minutes by adding 1 µL of 1M glycine pH 8.5. We then passed the sample though a PD-MiniTrap G-10 column (Cytiva). We equilibrated the column and eluted with the same buffer (10 mM HEPES pH 7, 25 mM NaCl, 2 mM DDM). We ran the eluted fractions on Reverse phase TLC plate with mobile phase consisting of 80% Methanol and 0.1% Trifluoroacetic acid. Fluorescence imaging of the TLC plate showed that in Fraction 1 (used in the paper) ≈ 90% of the dye was conjugated to the peptide.

##### *Fluorescence Imaging*

First, 0.5 µL of the alamethicin-atto655 (fraction 1) was added to 50 µL of GUVs, for a final concentration of 20 nM alamethicin-atto655 and 20 µM DDM (cmc 170 µM). Diluting detergent concentration below the cmc (critical micelle concentration) promotes peptide insertion into the membrane. For imaging, 10 µL of the alamethicin-GUVs were added to a BSA-passivated coverslip followed by 10 µL of condensates. Condensates were prepared 20 minutes before imaging at 2X concentration in the same buffer (380 mM glucose, 100 mM KCl, 10 mM HEPES pH 7) so that the concentration of the coacervating components matched the desired final concentration when mixed. The droplet sitting on the coverslip was then sandwiched with a microscope slide using a double-stick silicone isolator (Grace Bio-Labs).

Epifluorescence microscopy was performed on a Nikon Ti2-E automated inverted microscope with a 100x oil immersion objective (Plan Apo λ 100x Oil Ph3 DM) and a Kinetix sCMOS camera (Teledyne Photometrics). Images were acquired with the NIS Elements software. Phase contrast images were taken with 100 ms exposure. Epifluorescence images were taken using 488 nm excitation with Spectra-Penta filter cube and 515/30 nm emission filter for Fluorescein, and using 640 nm excitation with Spectra-Penta filter cube for Atto655.

##### *Partition coefficient analysis*

The partition coefficient of alamethicin was defined as the intensity of alamethicin-atto655 in the wetted membrane region divided by the intensity in the free membrane region ($K \equiv \frac{I_{wetted}}{I_{free}}$). Determination of partition coefficient was difficult due to moderate or low signal-to-background ratio, and background subtraction was not straightforward due to differential background originating from peptide partitioned in the condensates, background from the GUV lumen (mostly from out of focus light from membrane above and below the focal plane), and because sources of signal and background are separated by distances much less than the diffraction limit. To address this issue, we used a custom MATLAB script developed with the assistance of Claude (Anthropic) which extracted the line profiles perpendicular to the GUV membrane and fit a model to the data which separates the membrane signal from the background. Briefly, GUV and condensate outlines were manually traced in a MATLAB graphical user interface. The GUV outline was resampled and smoothed with a Gaussian. Each contour point on the membrane was classified as ‘free’ or ‘wetted’ by drawing a line normal to the contour at that point and evaluating whether a test point 0.3 µm from the membrane along the normal was inside the condensate. Regions very close to the 3-phase contact line were excluded from the analysis. The user also has the option to draw polygons to exclude objects from the analysis (e.g. neighboring condensates or vesicles). Line profiles along the membrane normal going from -1.5 µm (GUV lumen) to +1.5 µm (outside) were extracted. If the ends of a line profile crossed from one region into another region (e.g. GUV lumen to outer solution) they were truncated. Consecutive line profiles along the contour were averaged in bins of 0.15 µm (wetted) and 0.5 µm (free). Each bin profile $I(x)$ was fit to the equation:

$$
\begin{gathered}
I(x) = Ae^{-(x-x_0)^2/2\sigma^2} + [B_{in} + s_{in}(x - x_0)](1 - H) + [B_{out} + s_{out}(x - x_0)]H \\
H(x) = \frac{1}{2}\left[1 + erf\left(\frac{x - x_0}{\sqrt{2}\sigma}\right)\right]
\end{gathered}
\tag{1}
$$

The first term is the membrane intensity modeled as a gaussian point spread function (PSF) with amplitude $A$, position $x_0$ and standard deviation $\sigma$. The second and third terms are the GUV lumen and outer solution backgrounds levels respectively, modeled as a line weighted by a smoothed step function $H(x)$ which is a cumulative gaussian function centered at $x_0$ with the same standard deviation $\sigma$. The fitting was carried out by minimizing the sum of squared residuals with MATLABs fminsearch() function. Finally, the background subtracted membrane signal was calculated as:

$$
I_{mem} = \int Ae^{-(x-x_0)^2/2\sigma^2}dx = \sqrt{2\pi}A\sigma \tag{2}
$$

All bins were first fitted with $\sigma$ as a free parameter. All bins were then refitted with $\sigma$ fixed to the median $\sigma$ in the free membrane region $(\sigma_{free})$. If $\sigma_{free}$ and $\sigma_{wetted}$ agree within 10%, then the fixed $\sigma$ fits were used to calculate $K$. If not, the original fits were used. Finally, the partition coefficient was calculated as $K = \frac{\langle I \rangle_{wetted}}{\langle I \rangle_{free}}$ where $\langle \ldots \rangle$ denotes the average over bins.

To verify the functionality and validity of the code, an independent python script developed with the assistance of Claude (Anthropic) was used to generate simulated fluorescence images of GUVs wetted by condensates using equation 1 with predetermined parameter values and saved as TIFF files. We then analyzed these simulated images with the original MATLAB script to calculate $K$ and we found that it matched the theoretical prediction from the parameters used to generate the images.

GUVs were excluded from analysis based on the following criteria: GUV membrane was not clear for tracing, there was a membrane contrast of <5% over background, analysis code failed to fit the data because it did not detect a membrane peak, or there were other uninterpretable features. We also required GUVs to have $\sigma_{free}/\sigma_{wet}$ = 0.66-1.5.

*Electrophysiology data analysis*

A custom MATLAB script developed with the assistance of Claude (Anthropic) was used to analyze the alamethicin (voltage, current, time) data, according to the following steps and equations. Since each voltage step contained an initial capacitive current transient, we excluded the first 150 ms and the last

50 ms of each step from the analysis. The electrode offset current (measured from an initial 450 ms window at 0 V in the beginning of the recording) was subtracted. Next, the leak current was estimated from the median conductance of the lowest voltage steps (at which there was no channel activity) and finally the mean alamethicin conductance was calculated as:

$$G_{alm} = \frac{\langle I \rangle - I_{offset}}{V} - G_{leak} \tag{3}$$

The background RMS noise level was estimated from the intervals held at 0 V, and active samples were defined as those greater than 5x RMS noise. The duty cycle is then defined as the fraction of active samples in a step. Activation curves, $\ln(G) = aV + b$, were then fit using active cycles ($\mathrm{G}_{alm} > 1.5\ pS$, duty cycle > 0.01). The activation voltage shift $(\Delta V)$ was defined as the horizontal shift in a condition’s G-V data that best superimposes on the buffer only control fit from the same membrane. It is calculated as:

$$\Delta V = \frac{1}{n} \sum_{j=1}^{n} \frac{b_{control} + a_{control} V_j - \ln G_j}{a_{control}} \tag{4}$$

All quantities in Figure 3 from the main text were calculated by using the three selected step-cycles in a given recording whose individual duty cycles were closest to 0.4. For each condition, the mean duty cycle across membranes is reported in the main text. The apparent single-channel conductance[5, 6] was calculated from the current variance-to-mean ratio as

$$\gamma_{app} = \frac{1}{V} \frac{Var(I) - \sigma_{bg}^2}{(\langle I \rangle - G_{leak} V)} \tag{5}$$

where the background variance ($\sigma_{bg}^2$) was subtracted from the current variance and the background leak current $(I_{leak} = G_{leak} V)$ was subtracted from the mean current. For each recording, $\gamma_{app}$ was calculated per selected step-cycle and then averaged. Next, an open event was defined as a continuous segment where the current was above background (5x RMS noise) for at least 2 ms. The open event duration is then the duration of this segment. For each recording, open-events from the three selected step-cycles were pooled and the median open-event duration was calculated. Next the current autocorrelation can be expressed as,

$$\hat{\rho}_k = \hat{c}_k / \hat{c}_0, \qquad \hat{c}_k = \frac{1}{n-k} \sum_{t=1}^{n-k} (y_t - \bar{y})(y_{t+k} - \bar{y}) \tag{6}$$

where $\hat{c}_k$ is the sample autocovariance at lag k, $y_t$ is the current at sample t, $n$ is the number of samples, $k$ is the lag (in samples), and $\hat{\rho}_k$ is the normalized autocorrelation, was calculated using Wiener-Khinichin relation, which says that the autocovariance is the inverse Fourier transform of the power spectrum:

$$\hat{c}_k = \frac{1}{n-k} [\mathcal{F}^{-1}\{|\mathcal{F}(y - \bar{y})|^2\}]_k \tag{7}$$

The autocorrelation was calculated per cycle and then averaged. Since the current recordings had a finite length, a maximum lag $k = n/3$ was used because at large k, $n - k \rightarrow 0$ and the sum in equation 6 is over fewer terms, making the estimate noisy. For each recording, the autocorrelation functions from the three selected step-cycles were averaged, and the autocorrelation time constant was calculated as the lag at which the averaged autocorrelation function dropped to $(1/e)$ of its amplitude at 1 ms.

To verify the functionality and validity of the analysis code, an independent MATLAB script developed with the assistance of Claude (Anthropic) was used to generate simulated alamethicin current recordings that could be fed into the data analysis code. Based on the simulation parameters, analytical predictions could be made regarding the usual metrics (voltage shift, apparent single-channel conductance, autocorrelation, etc.), and these predictions closely matched the output of the data analysis code.
